# Structured, but not voluntary, exercise rescues diastolic function and clock gene signature in cardiometabolic HFpEF

**DOI:** 10.64898/2026.12.18.775111

**Authors:** Satoshi Bujo, Ankur Saini, Guillaume Bidault, Chie Bujo, Thomas Krieg, Martin Bahls, Melanie Paillard, Antonio Vidal-Puig, David A. Bechtold, John S. O’Neill, Pieterjan Dierickx, Ana Vujic

## Abstract

Exercise training is a cornerstone therapy for heart failure with preserved ejection fraction (HFpEF)^1^, yet whether it directly influences cardiac remodelling, and which molecular programmes drive cardiac adaptation, remains poorly understood^2,3^. Here, we show that structured treadmill training, unlike voluntary wheel running, restores diastolic function and exercise capacity without weight loss, and reverses cardiac clock-gene dysregulation in cardiometabolic HFpEF. Cardiac transcriptomics revealed restoration of core molecular clock networks, enriched for targets bound by the circadian transcription factors BMAL1, REV-ERBα and E4BP4, with comparable clock-gene changes in skeletal muscle but without clear modality-dependent restoration. Integrating bulk and single-nucleus transcriptomes from patients with HFpEF and HFrEF revealed more pronounced perturbation of these clock-gene programmes in HFpEF, evident across cardiac cell types, tracking with greater haemodynamic and clinical burden. Together, our findings identify transcriptional reprogramming of the cardiac molecular clock as a candidate modality-dependent mechanism linking structured exercise to diastolic recovery in HFpEF.

## Main

Heart failure with preserved ejection fraction (HFpEF) accounts for half of all heart failure cases, yet effective disease-modifying therapies are limited^4^. Cardiometabolic risk factors are associated with earlier HFpEF onset, and men with central obesity are increasingly represented among patients with HFpEF^5^. Endurance exercise training consistently improves functional capacity and quality of life in patients with HFpEF^1^, raising the question of whether these benefits reflect myocardial adaptation or primarily peripheral conditioning. Although exercise increases acute mechanical and metabolic demands that engage multi-organ crosstalk^6,7^, the HFpEF myocardium operates within a hostile systemic environment shaped by metabolic stress, systemic inflammation and abnormal myocardial loading^8^. Whether exercise can override these pathological cues to promote adaptive cardiac remodelling, and which molecular programmes may contribute to this response, remains unclear. Moreover, clinical heterogeneity, variable training adherence, and differing exercise modalities complicate interpretation of cardiac responses across studies^1,9^. Dissecting how distinct exercise regimens shape myocardial remodelling is therefore essential to uncover actionable therapeutic mechanisms for HFpEF.

To evaluate how exercise modality influences cardiac adaptation in cardiometabolic disease, male C57BL/6J mice received either normal chow (Ctrl) or a high-fat diet (HFD) and *N^ω^*-nitro-L-arginine methyl ester (L-NAME) for 7 weeks to establish cardiometabolic HFpEF^10^, followed by 7 weeks of either sedentary conditions or voluntary wheel running with continued dietary intervention (**Fig. 1a**). Sedentary HFpEF mice preserved left ventricular ejection fraction (LVEF) but developed increased wall thickness, elevated E/e′, prolonged isovolumic relaxation time (IVRT) and reduced global longitudinal strain (GLS), consistent with diastolic dysfunction and impaired longitudinal myocardial deformation (**Fig. 1b**). Voluntary wheel running (0.31 ± 0.22 km/day, mean ± s.d., *n* = 8) did not improve this cardiac phenotype in HFpEF, nor did it increase running distance or total work performed at the endpoint exercise tolerance test, or reduce body weight (**Fig. 1c**). Furthermore, HFpEF markedly reduced voluntary exercise engagement, with daily wheel-running distance remaining substantially lower relative to healthy controls (**Fig. 1d**).

**Fig. 1.**
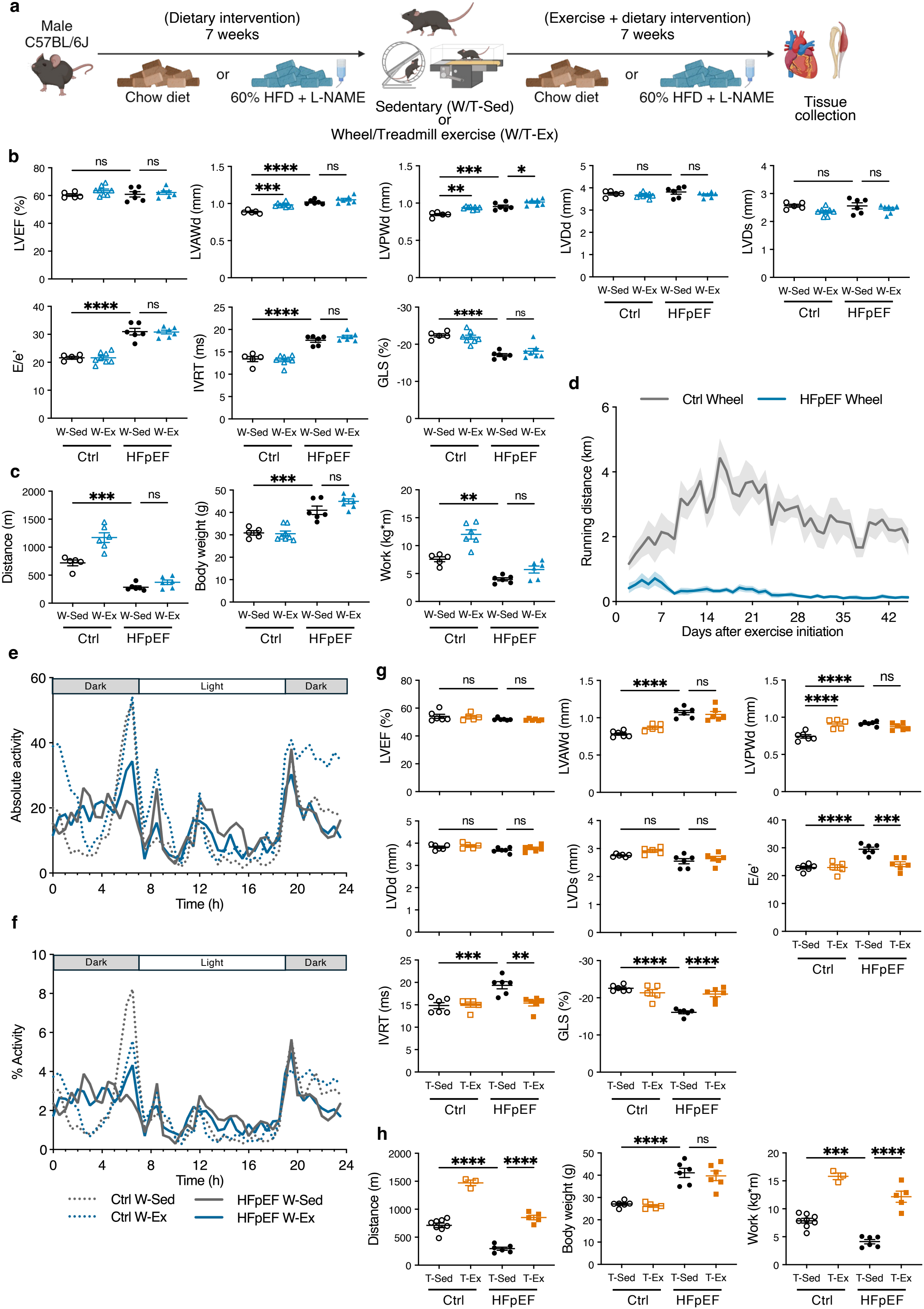
Structured treadmill exercise, but not voluntary wheel running, improves cardiac function and exercise capacity in cardiometabolic HFpEF. **a,** Schematic of the experimental design. Male C57BL/6J mice were exposed to chow or high-fat diet (HFD) and *N^ω^*-nitro-L-arginine methyl ester (L-NAME) for 7 weeks, followed by 7 weeks of sedentary conditions, voluntary wheel running or structured treadmill running with continued dietary intervention. Illustration created with BioRender.com. **b,** Echocardiographic parameters in the voluntary wheel-running cohort: left ventricular ejection fraction (LVEF), diastolic left ventricular anterior-wall thickness (LVAWd), diastolic left ventricular posterior-wall thickness (LVPWd), left ventricular end-diastolic dimension (LVDd), left ventricular end-systolic dimension (LVDs), E/e′, isovolumic relaxation time (IVRT) and global longitudinal strain (GLS) (*n* = 5–8 per group). **c,** Endpoint treadmill running distance and work performed (*n* = 5–6 per group), and body weight (*n* = 5–8 per group), in the wheel-running cohort. **d,** Daily voluntary wheel-running distance in control and HFpEF mice during the exercise intervention (*n* = 8 per group). Shaded bands indicate s.e.m. **e,f**, Mean 24-h home-cage activity profiles shown as absolute activity (e) and as a percentage of each mouse’s total daily activity (f) in the wheel-running cohort during week 6 of the intervention (*n* = 5–8 per group). **g**, Echocardiographic parameters in the treadmill cohort (*n* = 5–6 per group). h, Endpoint treadmill running distance and work performed (*n* = 3–8 per group), and body weight (*n* = 5–6 per group), in the treadmill cohort. Data are mean ± s.e.m. Statistical comparisons in b,c,g,h were performed using two-way ANOVA with Tukey’s multiple-comparisons test. *P < 0.05, **P < 0.01, ***P < 0.001, ****P < 0.0001; ns, not significant. Ctrl, control; HFpEF, heart failure with preserved ejection fraction; W-Sed, wheel-cohort sedentary; W-Ex, voluntary wheel exercise; T-Sed, treadmill-cohort sedentary; T-Ex, treadmill exercise.

To determine whether reduced running activity reflected intrinsic behavioural variability rather than HFpEF progression, we provided a separate cohort with wheel access before and throughout HFD/L-NAME exposure (Supplementary Fig. 1a). Voluntary running progressively declined following HFpEF induction (Supplementary Fig. 1b), accompanied within 1–2 weeks by an altered home-cage activity pattern marked by persistent blunting of the late-dark-phase peak (Supplementary Fig. 1c–e). Moreover, prior wheel access was insufficient to prevent HFpEF-associated cardiac remodelling (Supplementary Fig. 1f). Consistent with this, HFpEF disrupted the late dark phase home-cage activity in the main cohort, an alteration that was only partially attenuated by wheel access (**Fig. 1e,f**, Supplementary Fig. 2a). Together, these findings demonstrate that cardiometabolic HFpEF rapidly impairs voluntary exercise engagement and disrupts daily activity patterns, with voluntary wheel access proving insufficient to reverse cardiac dysfunction or exercise intolerance.

Given the limited efficacy of voluntary exercise, we next asked whether structured exercise could modify established cardiac dysfunction in HFpEF. Following 7 weeks of HFpEF induction, mice underwent 7 weeks of progressive treadmill running (5 days/week, 50 min/day moderate intensity) or matched sedentary conditions with continued dietary intervention (**Fig. 1a** and Supplementary Fig. 2b). Treadmill exercise was conducted at the start of the light phase (zeitgeber time [ZT] 0–2), directly following the late dark phase when HFpEF and control mice showed the greatest home-cage activity divergence (**Fig. 1e, f**). Treadmill exercise restored E/e′, IVRT, and GLS in HFpEF mice without regressing cardiac hypertrophy (**Fig. 1g**), indicating that functional improvement can occur independently of structural reversal. It also markedly enhanced exercise capacity, increasing total running distance and work performed, yet without weight loss (**Fig. 1h**). In line with this, changes in body weight were not significantly correlated with changes in E/e′ (Supplementary Fig. 2c). Thus, structured treadmill exercise rescues cardiac dysfunction and exercise intolerance in cardiometabolic HFpEF.

Given these modality-dependent responses, we next examined the myocardial transcriptional programmes underlying treadmill-mediated functional rescue. Gene set enrichment analysis (GSEA) of left ventricular bulk RNA-seq from ZT1–2 samples comparing treadmill-exercised versus sedentary HFpEF hearts revealed positive enrichment of mitochondrial metabolic processes and negative enrichment of rhythmic (circadian) biological processes among treadmill-responsive pathways (**Fig. 2a**). Cross-comparison of pathway-level exercise effects demonstrated that these pathways were preferentially modulated by treadmill exercise in the HFpEF myocardium, relative to controls (**Fig. 2b**). Among Reactome pathways significantly enriched in both the HFpEF and treadmill exercise rescue, six showed opposing directional signatures (**Fig. 2c**). Of these, the Circadian Clock pathway was most consistently aligned with both the Gene Ontology rhythmic process signature and the altered daily activity pattern of HFpEF mice. Specifically, GSEA showed positive enrichment of the circadian pathway in sedentary HFpEF hearts relative to controls, whereas treadmill exercise induced negative enrichment in HFpEF hearts (**Fig. 2d**), indicating that treadmill exercise reversed the direction of circadian pathway enrichment associated with HFpEF. Leading-edge analysis identified multiple clock-associated genes contributing to the rhythmic/circadian enrichment, prompting us to examine the core mammalian circadian transcriptional–translational feedback loop, including transcriptional activators and Period/Cryptochrome negative-feedback genes (Supplementary Fig. 3a). At the single-gene level, HFpEF markedly altered the cardiac clock-gene signature, with reciprocal changes in core clock activator and repressor genes (**Fig. 2e**). This pattern was not fully recapitulated by HFD or L-NAME alone (Supplementary Fig. 3b). Treadmill exercise partially restored these HFpEF-associated changes while minimally affecting control hearts (Supplementary Fig. 3c), suggesting selective reversal of the HFpEF-dependent clock-gene changes. Targeted cardiac RT-qPCR at ZT1–2 across the treadmill and wheel-running cohorts confirmed HFpEF-associated reciprocal changes in clock activator and repressor genes and their partial restoration with exercise (**Fig. 2f, g**). Directional restoration scores, with higher values reflecting greater reversal of HFpEF-associated clock-gene module changes, were significantly higher with treadmill than with voluntary wheel running for both activator and repressor modules (**Fig. 2h**). Although comparable clock-gene perturbations were present in skeletal muscle (SKM), this tissue showed no clear modality-dependent restoration (Supplementary Fig. 3d–f). Together, these findings identify selective reversal of cardiac clock-gene dysregulation as a distinctive transcriptional feature of treadmill exercise-induced functional rescue in murine cardiometabolic HFpEF.

**Fig. 2.**
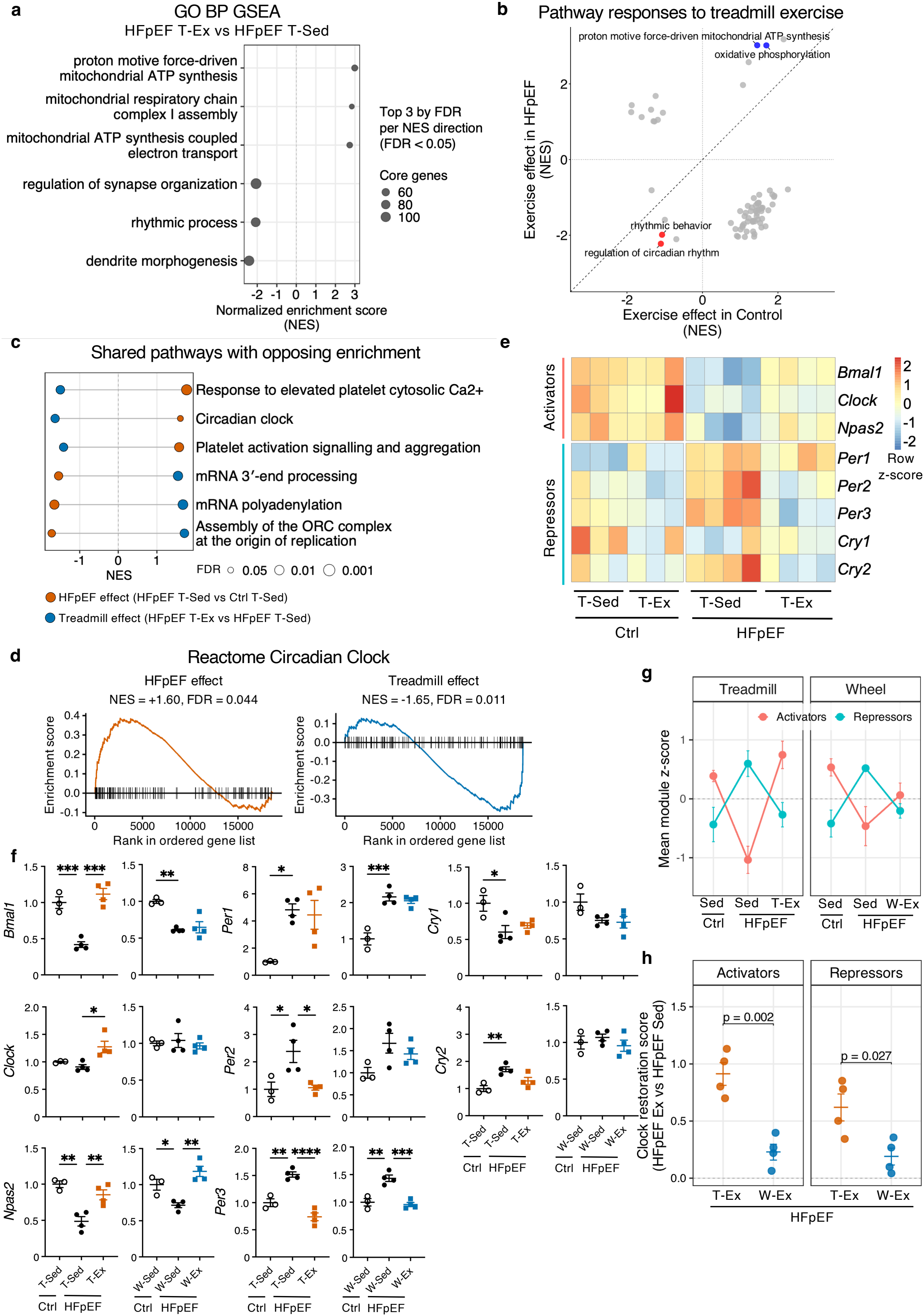
Treadmill exercise reverses the HFpEF-associated cardiac clock-gene signature. **a**, Gene Ontology Biological Process gene set enrichment analysis (GSEA) of left ventricular RNA-seq comparing treadmill-exercised with sedentary HFpEF hearts; the top three positively and negatively enriched pathways ranked by false discovery rate (FDR) are shown. **b**, Comparison of pathway-level treadmill exercise effects in control and HFpEF hearts. Selected mitochondrial and rhythmic/circadian pathways are highlighted. **c**, Significant shared Reactome pathways with opposite enrichment in the HFpEF-effect (HFpEF T-Sed versus control T-Sed) and treadmill-effect (HFpEF T-Ex versus HFpEF T-Sed) comparisons. **d**, GSEA plots for the Reactome Circadian Clock pathway in the HFpEF-effect and treadmill-effect comparisons. **e**, Row-scaled z-score heatmap of core cardiac clock-gene expression in the treadmill cohort. **f**, Cardiac RT-qPCR expression of clock activator and Period/Cryptochrome negative-feedback genes across treadmill and wheel-running cohorts (*n* = 3–4 per group). **g**, Cardiac clock activator and repressor module z-scores derived from the RT-qPCR panel (*n* = 3–4 per group). **h**, Directional clock-module restoration scores comparing treadmill and wheel exercise in HFpEF hearts; scores were calculated independently within each cohort relative to its own HFpEF sedentary group, and higher values indicate greater reversal of the HFpEF-associated expression change (*n* = 4 per group). Data in **f**–**h** are mean ± s.e.m. Statistical comparisons in **f** used one-way ANOVA with Tukey’s multiple-comparisons test; comparisons in **h** used two-tailed unpaired Student’s t-tests. For enrichment analyses, FDR values were adjusted for multiple testing using the Benjamini–Hochberg procedure. *P < 0.05, **P < 0.01, ***P < 0.001, ****P < 0.0001. RNA-seq group sizes were Ctrl T-Sed, *n* = 3; Ctrl T-Ex, *n* = 3; HFpEF T-Sed, *n* = 4; and HFpEF T-Ex, *n* = 4.

To place these single-timepoint changes in the context of normal diurnal expression profiles, we examined independent 24-h transcriptomic datasets to determine whether the genes responsive to treadmill exercise in HFpEF are canonically rhythmic in the healthy adult mouse heart. Differential gene expression analysis identified 25 genes (FDR < 0.05, |log2 fold change| > 0.5) that differed between treadmill-exercised and sedentary HFpEF hearts, 16 of which were also differentially expressed in sedentary HFpEF versus control hearts, including *Bmal1*, *Nr1d2* (*Rev-erbβ*), *Per2, Per3*, *Ciart*, *Bhlhe40, E4bp4/Nfil3,* and *Usp2* (**Fig. 3a**). Notably, 22 of the 25 genes showed expression changes opposite in direction to those observed in HFpEF. Out of the 23 genes detected in a 24-h time series in control hearts^11^, 16 (70%) were rhythmic. At ZT1–2, our tissue collection window, *Bmal1* is normally near its peak, whereas *Per2, Per3, Ciart, Usp2, Tef,* and *Hlf* are near their trough (**Fig. 3b**). HFpEF reduced *Bmal1* expression and increased several trough-phase genes at this timepoint, while treadmill exercise reversed these changes (**Fig. 2e,f and Fig. 3a**), indicating a clear deviation from the expected time-of-day expression pattern.

**Fig. 3.**
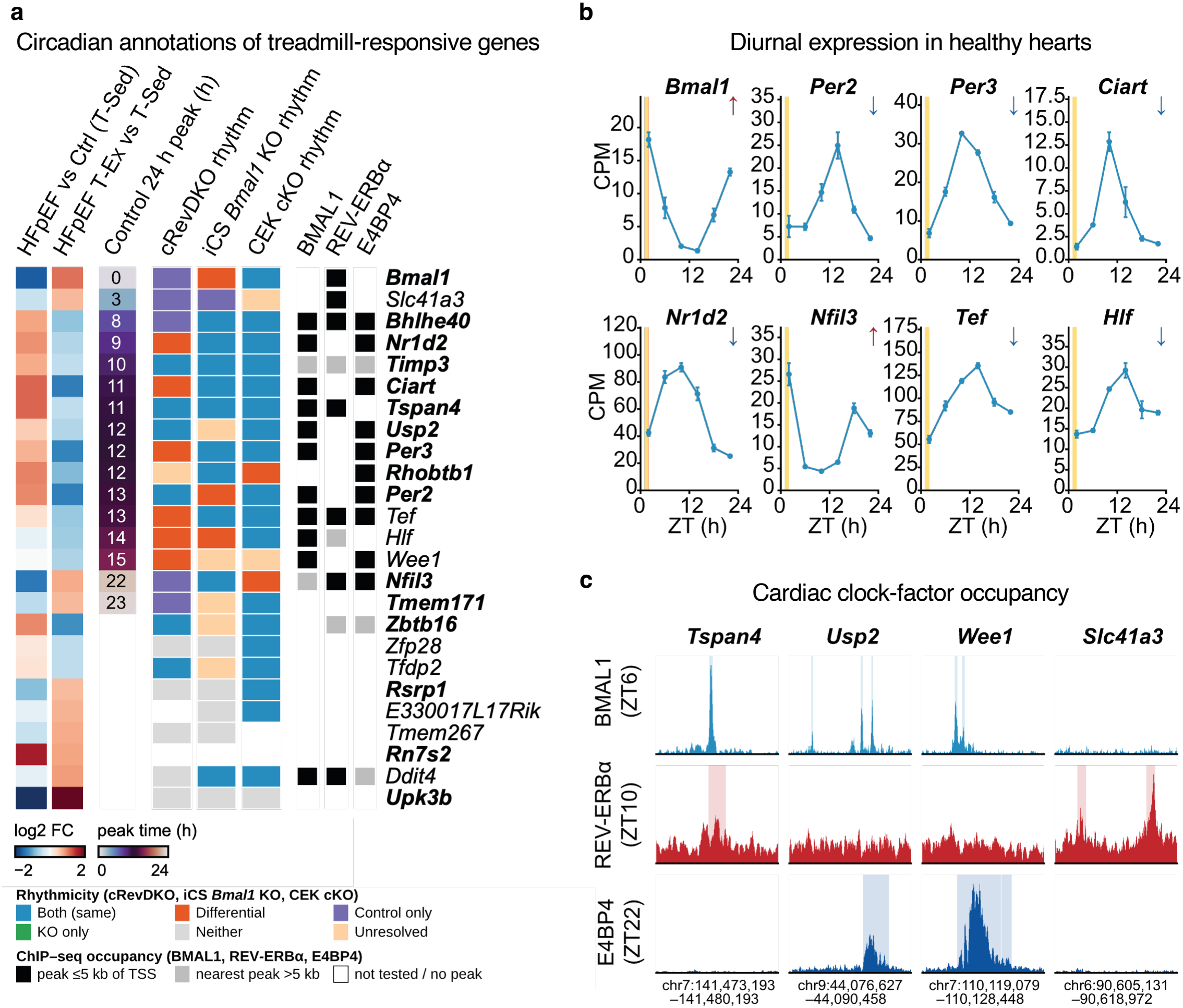
Treadmill-responsive genes show signatures of cardiac circadian regulation. **a**, Integration of 25 genes differentially expressed between treadmill exercise and sedentary HFpEF hearts (16 also differentially expressed in HFpEF vs control hearts, indicated by semibold gene names) with published cardiac diurnal transcriptomic (GSE152372^11^, GSE262714^12^ and GSE240710^13^) and ChIP-seq datasets (GSE110602^14^ and GSE153014^15^). Columns show HFpEF- and treadmill-effect gene-expression log2 fold changes, peak time in control heart, rhythmicity classifications in cardiomyocyte-specific *Rev-erbα/β* knockout (cRevDKO), inducible cardiomyocyte-specific *Bmal1* knockout (iCS *Bmal1* KO) and cardiomyocyte-specific *E4bp4* knockout (CEK) hearts (categories Both same, Differential, Control only, KO only, Neither and Unresolved, as defined in the Methods section), and BMAL1, REV-ERBα and E4BP4 ChIP-seq peak proximity to the transcriptional start site (TSS). **b**, Representative 24-h expression profiles of treadmill-responsive rhythmic genes in the healthy adult mouse heart. The yellow bar indicates the tissue collection window at zeitgeber time (ZT) 1–2. Arrows indicate the direction of expression change with treadmill exercise in HFpEF relative to sedentary HFpEF. Data are mean ± s.e.m. (*n* = 3 hearts per timepoint). CPM, counts per million. **c**, Representative cardiac ChIP-seq tracks showing BMAL1 (ZT6), REV-ERBα (ZT10) and E4BP4 (ZT22) occupancy at *Tspan4*, *Usp2*, *Wee1* and *Slc41a3*. Shaded regions denote peaks called for the respective factor. Tracks show ChIP-seq signal from pooled replicates, scaled to the total tag number of each library (BMAL1: deposited bigWig from merged, down-sampled replicates after removal of PCR duplicates; REV-ERBα and E4BP4: pooled-replicate bigWigs), and each factor is plotted on the same y-axis scale across loci. Ctrl, control; T-Sed, treadmill-cohort sedentary; T-Ex, treadmill exercise.

We next assessed cardiac circadian regulation of treadmill-responsive genes. Among rhythmic treadmill-responsive genes in each published diurnal RNA-seq dataset, 11 of 17 lost or changed rhythmicity in cardiomyocyte-specific *Rev-erbα/β* knockout (cRevDKO) hearts^11^, compared with 4 of 14 in inducible cardiomyocyte-specific *Bmal1* KO (iCS *Bmal1* KO)^12^ and 2 of 17 in cardiomyocyte-specific *E4bp4* KO (CEK) hearts^13^ (**Fig. 3a**). Treadmill-responsive genes are therefore sensitive to perturbation of the cardiac clock regulators under steady-state conditions. These genes were also enriched for promoter-proximal occupancy by circadian transcriptional regulators^14,15^. Binding within 5 kb of the transcriptional start site (TSS) was observed at 11 of 25 treadmill-responsive genes (44%) for BMAL1 (ZT6), 7 of 25 (28%) for REV-ERBα (ZT10) and 10 of 25 (40%) for E4BP4 (ZT22), compared with 6.0%, 1.6% and 3.9% of all detected genes (**Fig. 3a**). REV-ERBα peaks were found at *Bmal1*, *Nfil3*, *Tef*, *Bhlhe40*, *Tspan4*, *Ddit4* and *Slc41a3*, while *Per2*, *Per3*, *Ciart*, *Nr1d2*, *Usp2*, *Bhlhe40*, *Tef* and *Wee1* were bound by both BMAL1 and E4BP4. Importantly, this occupancy extended beyond canonical clock genes to treadmill-responsive genes such as *Tspan4*, *Usp2*, *Wee1* and *Slc41a3* (**Fig. 3c**). Together, these analyses suggest that a substantial proportion of treadmill-responsive genes are regulated by the cardiac circadian transcriptional network.

To establish the clinical relevance of these findings, we next investigated whether cardiac clock-gene dysregulation is a conserved feature of the failing human heart. Analysis of published human cardiac bulk RNA-seq datasets^16^ using GSEA showed significant negative enrichment of the Reactome Circadian Clock pathway in HFpEF compared with non-failing controls (**Fig. 4a**). Because this pathway contains activators and repressors that oscillate in antiphase, its enrichment direction may depend on collection time and cannot be directly compared between mice sampled at ZT1–2 and human hearts collected at unstandardised times. We therefore compared activators and repressors separately. At the group level, seven of eight core clock genes changed in the same direction in mouse and human HFpEF (**Fig. 4b**), and the same predefined modules showed lower activator scores in human HFpEF compared with controls (**Fig. 4c**). Comparison between heart failure with reduced ejection fraction (HFrEF) and HFpEF showed significant Circadian Clock enrichment in HFpEF relative to controls and HFrEF, whereas no significant pathway enrichment was detected in HFrEF versus control (**Fig. 4d**). At the gene level, however, seven of eight core clock genes were also differentially expressed in HFrEF versus controls, in the same direction as in HFpEF although changes were generally more pronounced in HFpEF (Fig. 4e). Cell-resolved analysis of human HFpEF single-nucleus RNA-seq data^17^ confirmed significant negative enrichment of the Circadian Clock pathway in cardiomyocytes, fibroblasts and pericytes (**Fig. 4f**). Gene-level analysis revealed both shared and differing patterns of core clock-gene expression changes across cell types (**Fig. 4g** and Supplementary Fig. 4a,b).

**Fig. 4.**
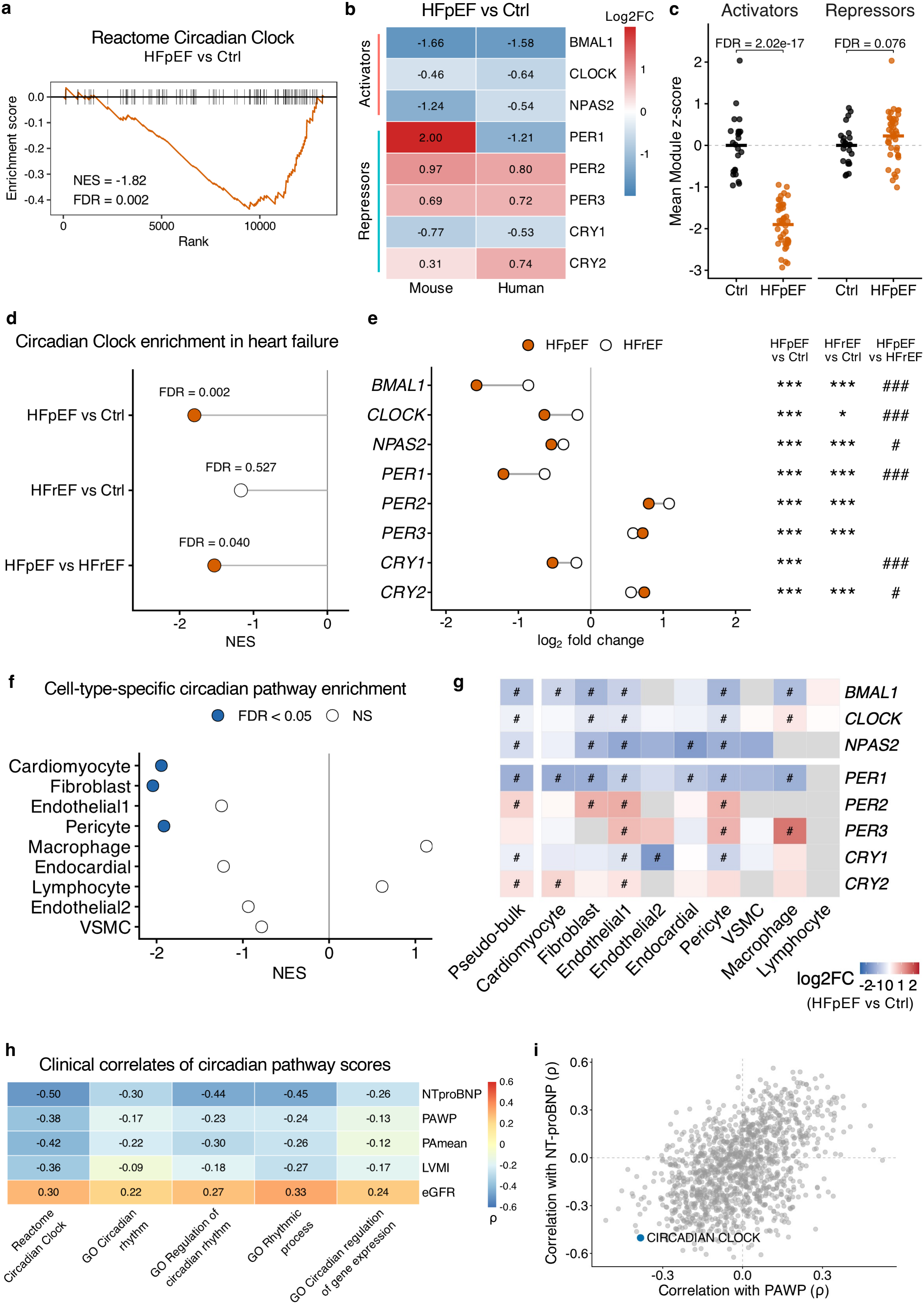
Human HFpEF exhibits circadian transcriptional dysregulation associated with haemodynamic and clinical disease burden. **a**, GSEA of the Reactome Circadian Clock pathway in published human cardiac bulk RNA-seq data (Zenodo: 10.5281/zenodo.4287234)^16^ comparing HFpEF (*n* = 41) with non-failing controls (Ctrl; *n* = 24). **b**, Cross-species comparison of core clock gene log2 fold changes in mouse and human HFpEF hearts relative to controls. **c**, Activator and repressor module scores in human non-failing control and HFpEF hearts, using the same clock-gene modules as in the mouse analysis and calculated from gene-level z-scores referenced to controls. **d**, Normalised enrichment score (NES) of the Reactome Circadian Clock pathway for HFpEF versus control, HFrEF versus control and HFpEF versus HFrEF comparisons (Ctrl, *n* = 24; HFpEF, *n* = 41; HFrEF, *n* = 30). **e**, Core clock-gene log2 fold changes in HFpEF and HFrEF relative to controls. **f**, Cell-type-specific Reactome Circadian Clock pathway NES from published human HFpEF single-nucleus RNA-seq analyses (SCP3342)^17^ (Ctrl, *n* = 24; HFpEF, *n* = 19). **g**, Cell-type-specific log2 fold-change heatmap for core clock genes in HFpEF versus control; grey tiles indicate unavailable data. **h**, Spearman correlation coefficients (ρ) between single-sample GSEA (ssGSEA) scores for five circadian gene sets and clinical measures in HFpEF (*n* = 41). **i**, Pathway-wide comparison of Spearman correlations between Reactome ssGSEA scores and pulmonary artery wedge pressure (PAWP) or NT-proBNP in HFpEF; the Reactome Circadian Clock pathway is highlighted. FDR values were adjusted for multiple testing using the Benjamini–Hochberg procedure. Asterisks in **e** indicate significant differential expression relative to controls, whereas number signs indicate differences between HFpEF and HFrEF in **e**, and between HFpEF and controls in **g**; *, #FDR < 0.05; **, ##FDR < 0.01; ***, ###FDR < 0.001. HFrEF, heart failure with reduced ejection fraction; PAmean, mean pulmonary artery pressure; LVMI, left ventricular mass index; eGFR, estimated glomerular filtration rate; VSMC, vascular smooth muscle cell.

Finally, Reactome Circadian Clock single-sample GSEA (ssGSEA) scores were significantly lower in the overall HFpEF cohort than in non-failing controls (P = 0.013). Within the HFpEF cohort, scores did not differ between New York Heart Association (NYHA) functional class II and class III–IV patients (Supplementary Fig. 4c) but correlated inversely with continuous clinical markers of haemodynamic stress and disease severity, including elevated NT-proBNP, pulmonary artery wedge pressure (PAWP), mean pulmonary artery pressure and left ventricular mass index, as well as reduced estimated glomerular filtration rate (**Fig. 4h**). In contrast, circadian pathway scores showed weak correlations with age, BMI, systolic and diastolic blood pressure (Supplementary Fig. 4d). Among 1,272 Reactome pathways, the Circadian Clock pathway showed one of the strongest inverse associations, ranking 12th for PAWP and 17th for NT-proBNP (**Fig. 4i**). Together, these translational findings strongly suggest that cardiac circadian transcriptional dysregulation is a prominent hallmark of human HFpEF that tracks with haemodynamic stress and disease severity.

Our findings show that exercise modality determines cardiac functional and transcriptional recovery in cardiometabolic HFpEF. Structured treadmill exercise improved diastolic function and enhanced exercise capacity without weight loss, while reversing the HFpEF-associated shift in cardiac clock-gene expression. These results align with previous preclinical reports that structured exercise or high-intensity interval training improved diastolic function^18,19^. Clinical studies have also reported improvements in diastolic function following structured exercise training in HFpEF, although findings have been heterogeneous and may depend on exercise modality and intensity^2,3,9,20,21^. In contrast to a prior study reporting improved exercise capacity after voluntary wheel access in mice^22^, which assessed voluntary wheel distance rather than maximal incremental treadmill capacity, we observed no functional gain in wheel-running HFpEF mice. Importantly, voluntary wheel running did enhance treadmill exercise capacity in healthy control mice, confirming that our endpoint test was sensitive to wheel-induced conditioning and indicating that HFpEF-driven exercise intolerance actively limits voluntary running engagement. This interpretation is reinforced by the progressive decline in wheel running even when wheel access preceded HFpEF induction, implicating disease-induced behavioural suppression alongside differences in exercise intensity, regularity, and time of day as contributors to these modality-dependent responses.

Transcriptomic analysis revealed enhanced mitochondrial and oxidative phosphorylation programmes, consistent with reported exercise-induced mitochondrial adaptation in the heart^23,24^. These metabolic programmes were accompanied by a distinct rhythmic/circadian transcriptional signature. Recent population-based studies have linked circadian disruption-related exposures to adverse cardiac remodelling and impaired myocardial deformation^25,26^. Preclinical studies have further linked disruption of the circadian clock to diastolic dysfunction, with chronic circadian disruption inducing an HFpEF-like phenotype and cardiomyocyte-specific *Bmal1* deletion causing diastolic dysfunction and adverse cardiac remodelling^27,28^. Voluntary wheel running did not rescue cardiac dysfunction following inducible cardiomyocyte-specific *Bmal1* deletion^29^. In our study, treadmill exercise produced both greater clock-gene reversal and greater phenotypic rescue than voluntary wheel running, suggesting that cardiac clock-gene state reflects exercise responsiveness in HFpEF. Integration with independent diurnal datasets further showed that many treadmill-responsive genes are rhythmic in the healthy heart and linked to cardiac clock regulation. HFpEF-associated alterations in daily activity patterns, together with changes in SKM clock-gene expression, suggest broader clock-related changes beyond the heart. However, we observed clear modality-dependent restoration in the heart but not in SKM, indicating a cardiac-selective response to exercise modality. Studies varying exercise timing or directly perturbing the cardiac clock will be required to determine whether the observed clock-gene changes contribute causally to exercise responsiveness and functional benefits in HFpEF.

The human analyses suggest that the cardiac clock-gene signature identified in the exercise model also reflects features of human HFpEF, extending its relevance beyond exercise responsiveness. Direct evidence for altered cardiac clock-gene expression in human heart failure remains limited and has largely come from explanted hearts with advanced cardiomyopathy^30^, making the circadian transcriptional changes observed here in HFpEF particularly notable. The concordant but smaller changes in HFrEF suggest that this transcriptional feature is shared across heart failure but more pronounced in HFpEF, where it extends across cardiomyocytes and non-myocyte populations. Lower circadian ssGSEA scores were associated with greater haemodynamic and clinical burden, but showed little or no association with age, BMI or blood pressure and were not clearly graded by NYHA functional class, suggesting that the circadian transcriptional phenotype is not simply attributable to these common cardiometabolic characteristics or symptom severity. These observations warrant longitudinal studies to determine whether circadian transcriptional alterations emerge early in HFpEF and how they evolve with disease progression, as well as interventional studies to determine whether exercise training restores cardiac clock-gene expression in patients.

Together, our findings link modality-dependent diastolic recovery in experimental HFpEF to reversal of a BMAL1-, REV-ERBα- and E4BP4-regulated cardiac clock-gene signature, and demonstrate that perturbation of cardiac clock-gene programmes tracks with haemodynamic and clinical severity in human HFpEF. Because murine tissues were sampled at a single time point and human tissues were collected at varying times using group-specific procedures, our data capture steady-state clock-gene expression changes rather than circadian rhythmicity, and longitudinal time-series analysis will therefore be required to distinguish transcriptional amplitude changes from circadian phase shifts. Nevertheless, by identifying cardiac molecular clock reprogramming as a selective hallmark of structured exercise adaptation, this work defines a testable framework for leveraging timed and targeted circadian exercise interventions to promote myocardial recovery in HFpEF.

## Methods

### Animals

Male C57BL/6J mice (5 weeks old) were obtained from Charles River Laboratories (UK). Mice were housed in groups or single-housed under specific-pathogen–free conditions at the University of Cambridge, with a 12 h:12 h light:dark cycle, controlled temperature (22 ± 1 °C), and humidity (55 ± 10%). Animals had ad libitum access to standard chow and water unless otherwise specified. Cardiometabolic heart failure with preserved ejection fraction (HFpEF) was induced using the two-hit high-fat diet (HFD)/Nω-nitro-L-arginine methyl ester (L-NAME) model^10^, which has been reported in both C57BL/6N and C57BL/6J mice^31,32^. Mice randomly assigned to the HFpEF group received an HFD (D12492, Research Diets, USA) ad libitum in combination with L-NAME (N5751, Sigma-Aldrich, USA) in drinking water at a concentration of 0.5 mg/ml. At the end of the experiments, mice were euthanised by CO₂ inhalation followed by cervical dislocation, and tissues were collected immediately. Terminal tissue collection was performed at a consistent zeitgeber time (ZT1–2), approximately 24 h after the final exercise or handling session, to minimise circadian variation and acute exercise effects.

### Exercise

For 14 weeks, cohorts were either chow-fed or fed an HFD with L-NAME. During the first 7 weeks, animals remained sedentary. At the start of week 8, mice were randomised to forced treadmill running using an Exer 3/6 treadmill (Columbus Instruments, USA), voluntary wheel running, or sedentary control conditions for an additional 7 weeks. Additional sedentary groups exposed to HFD alone or L-NAME alone for 14 weeks were included for comparison. In a separate cohort, voluntary wheel access or sedentary conditions were initiated 6 weeks before HFD/L-NAME exposure and maintained throughout the subsequent 10-week HFD/L-NAME period. For wheel-running groups, daily running distance was continuously recorded throughout the wheel-access period. In the treadmill cohort, sedentary mice were handled at the same time of day as treadmill-trained mice and walked on the treadmill at 12 m/min for 5 min to match handling and treadmill exposure. Treadmill running was performed 5 days per week in the morning, at the start of the light phase (ZT0–2). A progressive protocol with warm-up, steady running, and gradual increases in speed and incline was used, as follows:

- Week 1: 5 min at 12 m/min, then 45 min at 16 m/min, 0° incline
- Weeks 2–3 (Phase 1): 5 min at 12 m/min, then 45 min at 16 m/min, 10° incline
- Weeks 4–5 (Phase 2): 5 min at 12 m/min, then 45 min at 18 m/min, 10° incline
- Weeks 6–7 (Phase 3): 5 min at 12 m/min, then 45 min at 20 m/min, 10° incline

The two-hit treadmill-trained subgroup followed the same progressive protocol described above, except that week 1 was replaced by a structured acclimatisation phase, as two-hit mice tolerated the initial workload poorly:

- Day 1–2: 40 min at 12 m/min, then 10 min at 16 m/min, 0° incline
- Day 3: 20 min at 12 m/min, then 30 min at 16 m/min, 0° incline
- Day 4: 10 min at 12 m/min, then 40 min at 16 m/min, 0° incline
- Day 5: 5 min at 12 m/min, then 45 min at 16 m/min, 0° incline

### Exercise Tolerance Test

Exercise capacity was assessed at the study endpoint using a graded treadmill test. Mice were first acclimatised by running for 5 min at 12 m/min on a 20° incline. After acclimatisation, the treadmill speed was increased by 2 m/min every 4 min until exhaustion. Exhaustion was defined as the inability to continue running despite a gentle nudge and was confirmed if a mouse failed to re-engage after three consecutive prompts. For each animal, the total running time, distance, and maximal speed achieved were recorded. Work performed was calculated as previously described^33^ from body weight and vertical distance: body weight (kg) × distance run (m) × sin(20°). Values are expressed as kg·m.

### Home-cage activity monitoring

Home-cage activity was continuously monitored in sedentary and wheel-running control and HFpEF mice using the digitally ventilated cage system (DVC; Tecniplast, UK). In the 7-week intervention cohort, activity was monitored throughout the intervention period after randomisation, and data collected during days 35-41 of the intervention (week 6) were averaged across days to generate a mean 24-h activity profile. Spontaneous cage activity and locomotion index values were recorded and visualised using DVC Analytics software. For normalised profiles, activity in each time bin was expressed as a percentage of each mouse’s total activity for that day, and values were then averaged across the 7-day period. In the separate cohort with wheel access initiated before HFD/L-NAME exposure, 24-hour activity profiles were analysed before exposure (weeks −1 to 0), during early exposure (weeks 1–2), and during late exposure (weeks 8–9). Activity monitoring was not performed in the treadmill exercise groups.

### Echocardiography

Transthoracic echocardiography was performed using a Vevo 3100 imaging system (FUJIFILM VisualSonics, Canada). Mice were anaesthetised with isoflurane, and heart rate was maintained between 400 and 600 bpm during image acquisition. B-mode parasternal long-axis views, M-mode short-axis views, pulsed-wave Doppler images of mitral inflow, and tissue Doppler images of the mitral annulus were acquired. Image analysis was performed using Vevo LAB software version 5.10.0 (FUJIFILM VisualSonics).

### RNA isolation

Total RNA was isolated from mouse cardiac left ventricular and gastrocnemius skeletal muscle tissues using either the RNeasy Mini Kit (QIAGEN, Germany) or the PureLink RNA Mini Kit (Thermo Fisher Scientific, USA), according to the manufacturers’ instructions.

### Bulk RNA-seq analysis

Total RNA extracted from cardiac left ventricles was submitted to the JCBC BRC Phenotyping Core, University of Cambridge. RNA quality was assessed using a TapeStation system (Agilent Technologies, USA), and only samples with an RNA integrity number (RIN) ≥ 8 were processed further. Poly(A)-selected libraries were prepared and sequenced on an Illumina NovaSeq X instrument to a depth of approximately 50 million reads per sample. Raw sequencing reads were aligned to the Mus musculus GRCm39 reference genome using HISAT2 by the Babraham Institute Bioinformatics facility, Cambridge. Gene-level read counts were generated using featureCounts with Ensembl GRCm39 gene annotations. Differential expression analysis was performed using DESeq2 (version 1.46.0), and genes were ranked by the DESeq2 Wald statistic for preranked gene set enrichment analysis (GSEA). Gene Ontology (GO) Biological Process and Reactome gene sets were obtained using msigdbr (version 26.1.0; MSigDB v2026.1) and analysed using fgsea (version 1.32.4), restricting analyses to gene sets containing 10–500 genes. Heatmaps of sample-level gene expression were generated from row-scaled variance-stabilised counts, whereas leading-edge heatmaps display log2 fold changes for the indicated comparisons.

### RT-qPCR and module-score analysis

cDNA was synthesised using the High-Capacity cDNA Reverse Transcription Kit (Thermo Fisher Scientific) according to the manufacturer’s instructions. qPCR was performed using PowerUp SYBR Green Master Mix (Thermo Fisher Scientific) on a QuantStudio 5 Real-Time PCR System (Thermo Fisher Scientific). Primer sequences are listed below. Relative gene expression was quantified using the relative standard curve method and normalised to *Tbp* expression.

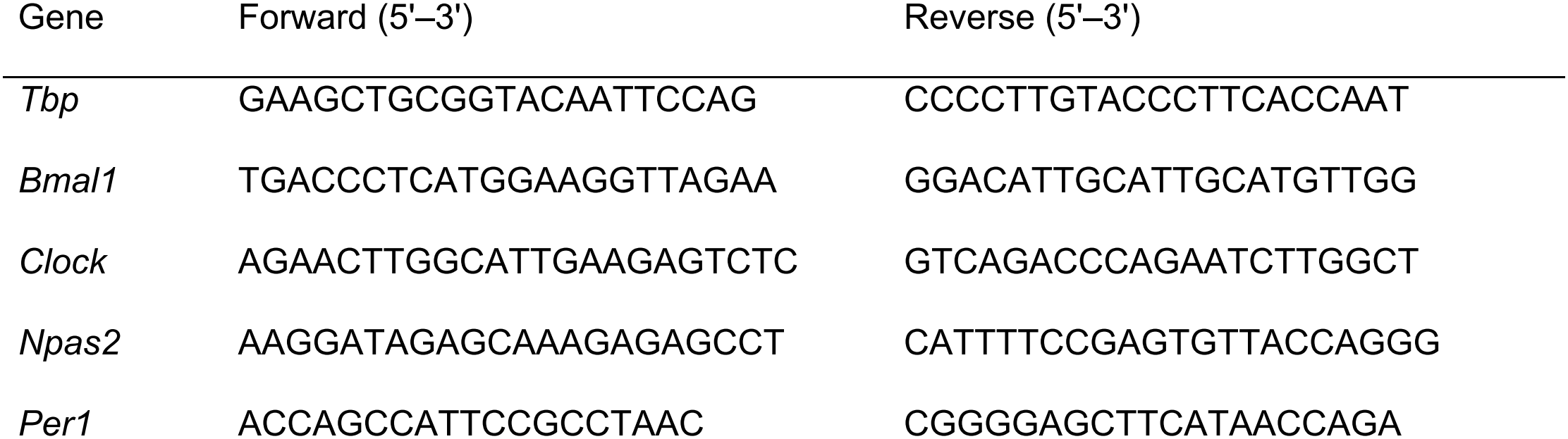
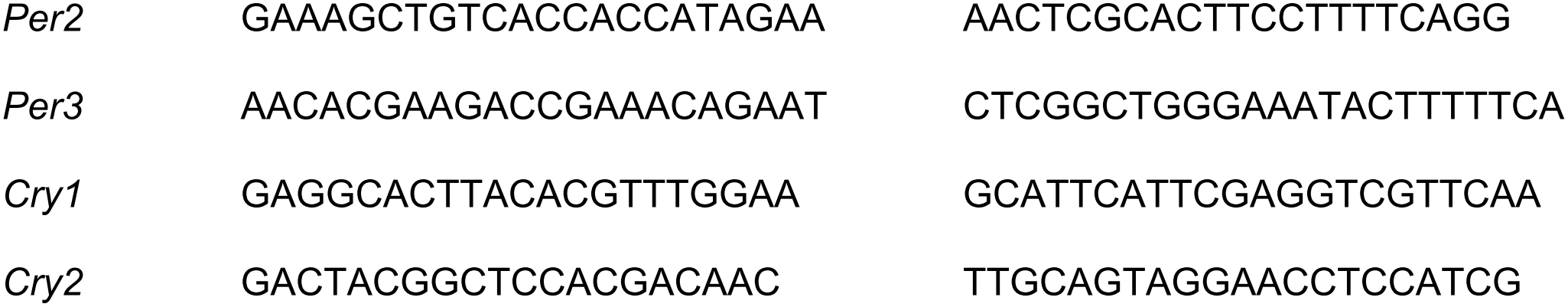

The RT-qPCR panel was selected to capture representative components of the mammalian circadian transcriptional–translational feedback loop, including transcriptional activators (*Bmal1*, *Clock*, and *Npas2*) and Period/Cryptochrome negative-feedback genes (*Per1*, *Per2*, *Per3*, *Cry1*, and *Cry2*)^34^. This targeted RT-qPCR validation focused on the HFpEF context, because the RNA-seq data showed only modest differences between sedentary control and treadmill-exercised control hearts. Accordingly, control treadmill and wheel exercise groups were not included in this analysis. For module-level analysis, expression values were z-scored within each gene across samples, and module scores were calculated by averaging gene-level z-scores within each module for each sample. The activator module comprised *Bmal1*, *Clock*, and *Npas2*, whereas the repressor module comprised *Per1*, *Per2*, *Per3*, *Cry1*, and *Cry2*. Directional restoration scores were calculated within each tissue and exercise protocol using the RT-qPCR clock-gene panel. Scores were calculated as the log2 fold change of HFpEF exercise group versus the matched HFpEF sedentary group, followed by sign adjustment according to the direction of HFpEF-induced change relative to the corresponding sedentary control group. Positive values indicate restoration towards the sedentary control expression pattern.

### Independent cardiac circadian transcriptomic and ChIP-seq analyses

Treadmill-responsive genes were defined as genes differentially expressed between treadmill-exercised and sedentary HFpEF hearts (FDR < 0.05, |log2 fold change| > 0.5). Rhythmicity was assessed by re-analysing four published 24-h cardiac RNA-seq datasets with one identical pipeline. Published rhythmicity calls were not used. The control time series (healthy adult heart) and the cardiomyocyte-specific *Rev-erbα/β* DKO (cRevDKO) hearts were taken from GSE152372^11^ (floxed control and KO mice, 2 months of age, ZT2–22, harvested every 4h, *n* = 3 per timepoint and genotype), the inducible cardiomyocyte-specific *Bmal1* KO from GSE262714^12^ (males, 12 timepoints every 4h over 48h, *n* = 2 per timepoint and genotype) and the cardiomyocyte-specific *E4bp4* KO (CEK) from GSE240710^13^ (males, ZT0–21, every 3h, *n* = 4 per timepoint and genotype). Raw counts were filtered for genes with a mean log2(CPM+1) > 1. Within each condition, a gene was called rhythmic when both JTK_CYCLE (24-h period; adjusted *P* < 0.05, as reported by MetaCycle) and dryR harmonic regression (Benjamini-Hochberg-adjusted *P* < 0.05) were significant, and peak time was taken from the dryR fit. To compare genotypes, genes with a JTK_CYCLE adjusted *P* < 0.05 in either genotype were assigned by dryR two-group model selection on raw counts, accepting the best model when its model confidence weight (BICW) was > 0.6, to the categories ‘Both same’ (rhythmic in both genotypes with the same amplitude and phase), ‘Differential’ (rhythmic in both genotypes with different amplitude and/or phase), ‘Control only’ or ‘KO only’ (rhythmic in one genotype only) or ‘Neither’ (arrhythmic in both genotypes). Genes passing the JTK_CYCLE filter with BICW ≤ 0.6 were labelled ‘Unresolved’, and genes with a JTK_CYCLE adjusted *P ≥* 0.05 in both genotypes were labelled ‘Neither’. Published cardiac ChIP-seq datasets were used to assess BMAL1 (ZT6; GSE110602^14^), REV-ERBα (ZT10; GSE153014^15^) and E4BP4 (ZT22; GSE153014) occupancy. Promoter-proximal binding was defined as a ChIP-seq peak within 5 kb of the transcriptional start site. Peaks were used as called for each dataset (BMAL1: HOMER, -style factor with input control, as deposited; REV-ERBα: HA-tagged versus WT hearts, FDR < 0.05 and ≥ 2-fold enrichment; E4BP4: E4BP4 against IgG, FDR < 0.05 (as described in Dierickx et al., 2022^15^)) and were assigned to the nearest transcriptional start site with HOMER annotatePeaks.pl (mm10).

### Human HFpEF transcriptomic data analysis

Published processed human cardiac bulk RNA-seq data were obtained from Hahn et al., 2021^16^. For preranked GSEA, genes were ranked by the published z-statistic, with the entry showing the largest absolute z-statistic retained for duplicated gene symbols. Reactome gene sets were obtained using msigdbr (version 26.1.0; MSigDB v2026.1) and analysed using fgsea (version 1.32.4), restricting analyses to gene sets containing 10–500 genes, across all pairwise comparisons among non-failing controls, HFpEF and heart failure with reduced ejection fraction (HFrEF). For human module-level analysis, the same predefined activator and repressor gene sets used in the mouse analysis were applied. Expression values were z-scored relative to non-failing controls, and module scores were calculated by averaging gene-level z-scores within each module. Reactome Circadian Clock single-sample GSEA (ssGSEA) scores were compared between non-failing controls and patients with HFpEF using a two-sided Wilcoxon rank-sum test. For analyses stratified by NYHA functional class, differences among non-failing controls, NYHA class II and NYHA class III–IV HFpEF groups were assessed using the Kruskal–Wallis test followed by Dunn’s multiple-comparisons test with Holm correction. For analyses of continuous clinical characteristics, ssGSEA scores were calculated for five circadian gene sets derived from Reactome and GO, and associations were assessed using Spearman correlation.

Published human HFpEF single-nucleus RNA-seq results were obtained from Hahn et al., 2026^17^. Reported cell-type-specific log2 fold changes for selected clock genes were extracted from the published differential expression table and used for heatmap visualisation. Clock-related Reactome pathway terms were selected from the published HFpEF versus control Reactome gene set enrichment analysis table by cell type. No new single-cell processing or gene set enrichment analysis was performed. The bulk and single-nucleus datasets were derived from the same biobanks and include overlapping samples. The two analyses are therefore not statistically independent.

### Statistics

Statistical analyses were performed using GraphPad Prism (version 10.6.1) or R (version 4.4.3). Two-group comparisons were performed using two-tailed unpaired Student’s *t*-tests or Wilcoxon rank-sum tests. Multiple-group comparisons were performed using one-way or two-way ANOVA with Tukey’s multiple-comparisons test, or the Kruskal–Wallis test followed by Dunn’s multiple-comparisons test with Holm correction. Longitudinal data with missing values were analysed using a mixed-effects model with Sidak’s multiple-comparisons test. Associations with continuous variables were assessed using Spearman correlation. For transcriptomic and pathway-level analyses involving multiple testing, P values were adjusted using the Benjamini–Hochberg FDR procedure. P < 0.05 or FDR < 0.05 was considered statistically significant.

## Study approval

All animal procedures were performed in accordance with the University of Cambridge Animal Welfare and Ethical Review Body (AWERB) and were approved under UK Home Office project licences PP4344323 and PP1467295.

## Data availability

Mouse cardiac RNA-seq data generated in this study will be deposited in the Gene Expression Omnibus (GEO). Data are available from the corresponding author upon reasonable request. Publicly available mouse transcriptomic and ChIP-seq datasets analysed in this study are accessible under accession numbers GSE152372, GSE262714, GSE240710, GSE110602 and GSE153014. Published human cardiac bulk RNA-seq data were obtained from Hahn et al^16^. (Zenodo: https://doi.org/10.5281/zenodo.4287234), and human single-nucleus RNA-seq results were obtained from Hahn et al^17^. (Single Cell Portal: SCP3342).

## Code availability

Analyses were performed using published software packages as described in the Methods. Custom R scripts used for data analysis are available from the corresponding author upon reasonable request.

## Author contributions

S.B., A.S., and A.V. designed the study. S.B., A.S., G.B., and A.V. performed the experiments. S.B., A.S., C.B., and P.D. analysed the data. S.B., G.B., T.K., M.B., M.P., A.V.P., D.A.B., J.S.O., P.D., and A.V. wrote and edited the manuscript. All authors read and approved the final version of the manuscript.

## References

1. Landsteiner, I., Verwerft, J., Belov, D., Verbrugge, F. H. & Lewis, G. D. Heart failure and preserved ejection fraction: pathophysiology, clinical assessment, and management of exercise intolerance. Eur. Heart J. 47, 3065–3101 (2026).

2. Edelmann, F. et al. Exercise training improves exercise capacity and diastolic function in patients with heart failure with preserved ejection fraction: results of the Ex-DHF (Exercise training in Diastolic Heart Failure) pilot study. J. Am. Coll. Cardiol. 58, 1780–1791 (2011).

3. Edelmann, F. et al. Combined endurance and resistance exercise training in heart failure with preserved ejection fraction: a randomized controlled trial. Nat. Med. 31, 306–314 (2025).

4. Borlaug, B. A., Sharma, K., Shah, S. J. & Ho, J. E. Heart Failure With Preserved Ejection Fraction: JACC Scientific Statement. J. Am. Coll. Cardiol. 81, 1810–1834 (2023).

5. Schiattarella, G. G. & Hill, J. A. Clinical landscape of cardiometabolic heart failure with preserved ejection fraction. Nature 659, 901–914 (2026).

6. Ashcroft, S. P., Stocks, B., Egan, B. & Zierath, J. R. Exercise induces tissue-specific adaptations to enhance cardiometabolic health. Cell Metab. 36, 278–300 (2024).

7. Hastings, M. H. et al. Intrinsic and extrinsic contributors to the cardiac benefits of exercise. JACC Basic Transl. Sci. 9, 535–552 (2024).

8. Peikert, A., Vacca, A., Norata, G. D., Schiattarella, G. G. & Osto, E. Cellular interactions and immunometabolic mechanisms in heart failure with preserved ejection fraction: From molecular mechanisms to clinical evidence. Circ. Heart Fail. e012674 (2026).

9. Kamaladasa, Y., Sabag, A., Tran, D., Guglielmi, G. & O’Sullivan, J. F. Sedentarism in the HFpEF spectrum: Is exercise the remedy? JACC Asia S2772-3747(26)00718–0 (2026).

10. Schiattarella, G. G. et al. Nitrosative stress drives heart failure with preserved ejection fraction. Nature 568, 351–356 (2019).

11. Song, S. et al. Myocardial Rev-erb-mediated diurnal metabolic rhythm and obesity paradox. Circulation 145, 448–464 (2022).

12. Zhang, X., et al. The core circadian clock factor, Bmal1, transduces sex-specific differences in both rhythmic and nonrhythmic gene expression in the mouse heart. Function (Oxf.) 6, zqae053 (2025).

13. Mia, S. et al. Novel roles for the transcriptional repressor E4BP4 in both cardiac physiology and pathophysiology. JACC Basic Transl. Sci. 8, 1141–1156 (2023).

14. Beytebiere, J. R. et al. Tissue-specific BMAL1 cistromes reveal that rhythmic transcription is associated with rhythmic enhancer-enhancer interactions. Genes Dev. 33, 294–309 (2019).

15. Dierickx, P. et al. Circadian REV-ERBs repress E4bp4 to activate NAMPT-dependent NAD+ biosynthesis and sustain cardiac function. *Nat*. Cardiovasc. Res. 1, 45–58 (2022).

16. Hahn, V. S. et al. Myocardial Gene Expression Signatures in Human Heart Failure With Preserved Ejection Fraction. Circulation 143, 120–134 (2021).

17. Hahn, V. S. et al. Single-cell analysis of human heart failure with preserved ejection fraction. Circ. Res. 139, e327433 (2026).

18. Liu, K. et al. Exercise training ameliorates myocardial phenotypes in heart failure with preserved ejection fraction by changing N6-methyladenosine modification in mice model. Front Cell Dev Biol 10, 954769 (2022).

19. Pino-De la Fuente, F., et al. High-intensity interval training attenuates the progression of diastolic and skeletal muscle dysfunction in the two-hit mouse model of HFpEF. Life Sci. 389, 124248 (2026).

20. Mueller, S. et al. Effect of high-intensity interval training, moderate continuous training, or guideline-based physical activity advice on peak oxygen consumption in patients with heart failure with preserved ejection fraction: A randomized clinical trial. JAMA 325, 542–551 (2021).

21. Gevaert, A. B. et al. Training-induced change of diastolic function in heart failure with preserved ejection fraction. ESC Heart Fail. 12, 1652–1662 (2025).

22. Quiriarte, H. et al. Exercise therapy rescues skeletal muscle dysfunction and exercise intolerance in cardiometabolic HFpEF. JACC Basic Transl. Sci. 9, 1409–1425 (2024).

23. Khetarpal, S. A. et al. Cardiac adaptation to endurance exercise training requires suppression of GDF15 via PGC-1α. *Nat*. Cardiovasc. Res. 4, 1277–1294 (2025).

24. Amar, D. et al. The mitochondrial multi-omic response to exercise training across rat tissues. Cell Metab. 36, 1411–1429.e10 (2024).

25. Dai, J., Dai, W., Heianza, Y. & Qi, L. Nighttime light exposure and cardiac structure and function. Eur. Heart J. 47, 6489–6502 (2026).

26. Gao, Y. et al. Night shift work and subclinical cardiac remodelling: a multi-omic CMR study in 42 671 individuals. Eur. Heart J. Cardiovasc. Imaging jeag268 (2026).

27. Che, Y. et al. Chronic circadian rhythm disorder induces heart failure with preserved ejection fraction-like phenotype through the Clock-sGC-cGMP-PKG1 signaling pathway. Sci. Rep. 14, 10777 (2024).

28. Ingle, K. A. et al. Cardiomyocyte-specific Bmal1 deletion in mice triggers diastolic dysfunction, extracellular matrix response, and impaired resolution of inflammation. Am. J. Physiol. Heart Circ. Physiol. 309, H1827–36 (2015).

29. Yusifova, M. et al. Voluntary wheel running exercise does not attenuate circadian and cardiac dysfunction caused by conditional deletion of Bmal1. J. Biol. Rhythms 38, 290–304 (2023).

30. Gentile, F. et al. The chronobiology of human heart failure: clinical implications and therapeutic opportunities. Heart Fail. Rev. 30, 103–116 (2025).

31. Tong, D. et al. Female sex is protective in a preclinical model of heart failure with preserved ejection fraction. Circulation 140, 1769–1771 (2019).

32. Srinivas, B. et al. Unveiling the vulnerability of C57BL/6J female mice to HFpEF and its related complications. J. Mol. Cell. Cardiol. Plus 7, 100062 (2024).

33. Avila, J. J., Kim, S. K. & Massett, M. P. Differences in exercise capacity and responses to training in 24 inbred mouse strains. Front. Physiol. 8, 974 (2017).

34. Takahashi, J. S. Transcriptional architecture of the mammalian circadian clock. Nat. Rev. Genet. 18, 164–179 (2017).

