## Supplementary Figures for "Structured, but not voluntary, exercise rescues diastolic function and clock gene signature in cardiometabolic HFpEF"

### Supplementary Figure 1

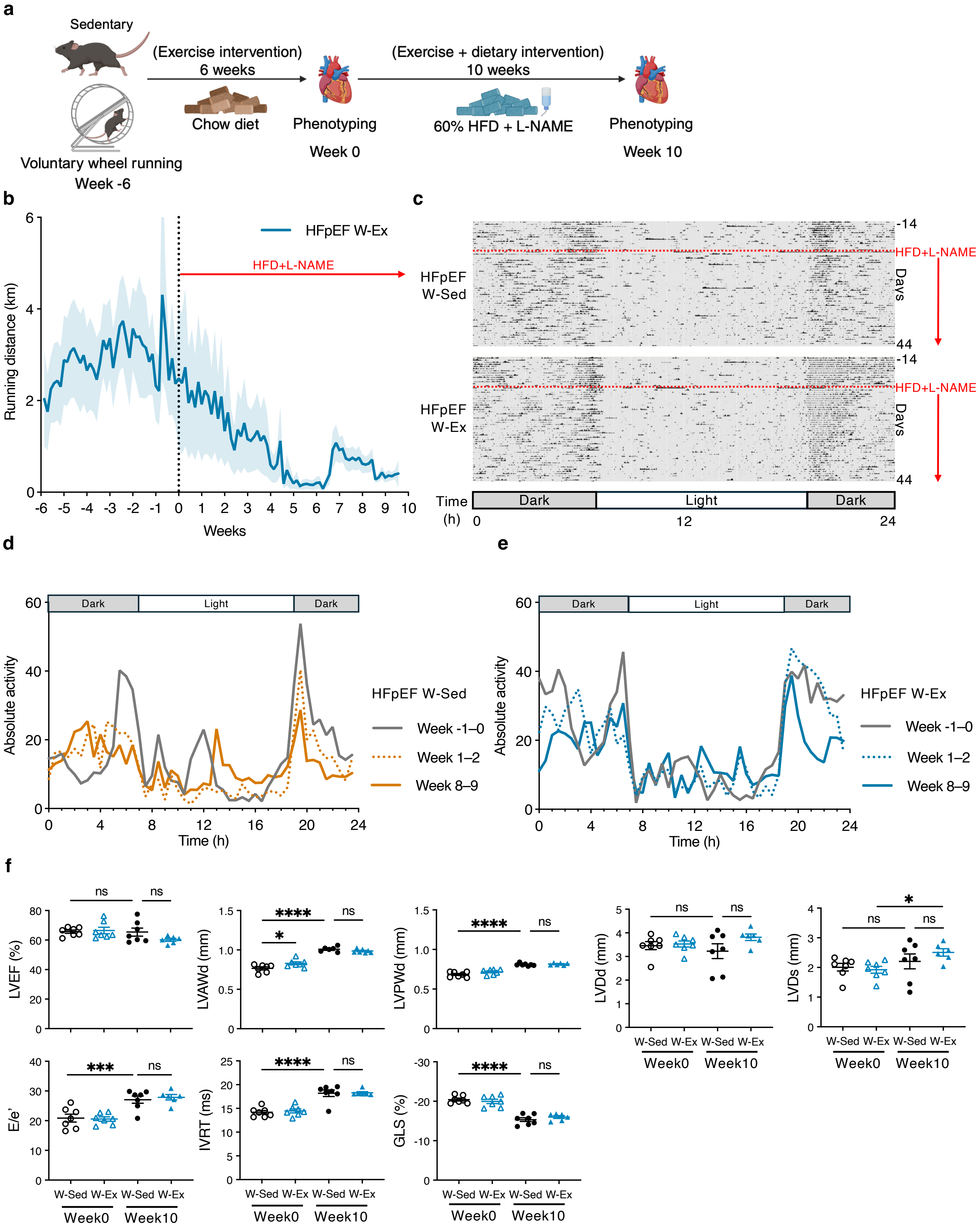

**Supplementary Fig. 1 Voluntary wheel running declines during HFpEF development despite prior wheel access.**

**a**, Schematic of the experimental design. Sedentary conditions or voluntary wheel running were initiated 6 weeks before HFD/L-NAME exposure and maintained throughout the subsequent 10-week dietary intervention. Illustration created with BioRender.com. **b**, Daily voluntary wheel-running distance before and during HFD/L-NAME exposure ($n = 6$ per group). Shaded bands indicate s.e.m. **c**, Representative actograms from mice in the sedentary and wheel-running HFpEF cohorts spanning the period before and after HFD/L-NAME initiation. **d**,**e**, Mean 24-h absolute home-cage activity profiles in sedentary (**d**) and wheel-running (**e**) HFpEF cohorts before exposure (weeks −1 to 0), during early exposure (weeks 1–2) and during late exposure (weeks 8–9) ($n = 6$ per group). **f**, Echocardiographic parameters at week 0 and week 10 in sedentary and wheel-running mice: LVEF, LVAWd, LVPWd, LVDd, LVDs, E/e′, IVRT and GLS ($n$ = 6–7 per group; one HFpEF mouse died before the week 10 assessment). Data are mean ± s.e.m. Statistical comparisons were performed using a mixed-effects model with Sidak’s multiple-comparisons test. *$P < 0.05$, **$P < 0.01$, ***$P < 0.001$, ****$P < 0.0001$; ns, not significant.

### Supplementary Figure 2

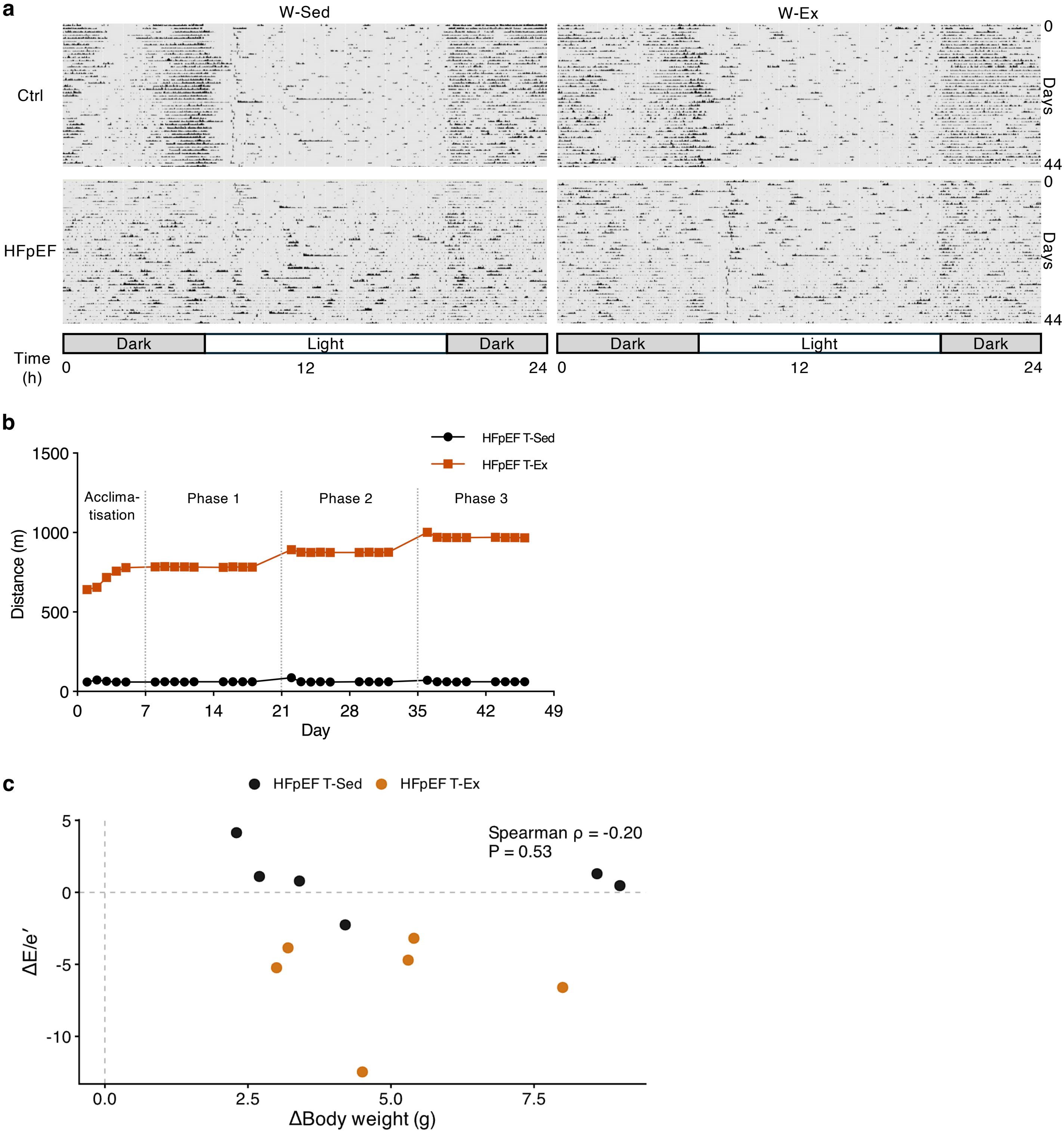

**Supplementary Fig. 2 Home-cage activity actograms and treadmill intervention characteristics in HFpEF.**

**a**, Representative actograms from sedentary and wheel-running control and HFpEF mice recorded during the 7-week post-randomisation intervention period. Dark and light phases are indicated. **b**, Daily treadmill running distance during the 7-week structured exercise intervention in HFpEF mice. The acclimatisation and progressive exercise phases are indicated and defined in the Methods; sedentary mice underwent matched treadmill handling/exposure. **c**, Relationship between changes in body weight and $E/e'$ in sedentary and treadmill-exercised HFpEF mice ($n = 6$ per group). Changes were calculated as post-treadmill intervention minus pre-treadmill intervention values. The Spearman correlation coefficient ($\rho$) and P value across HFpEF mice are shown.

### Supplementary Figure 3

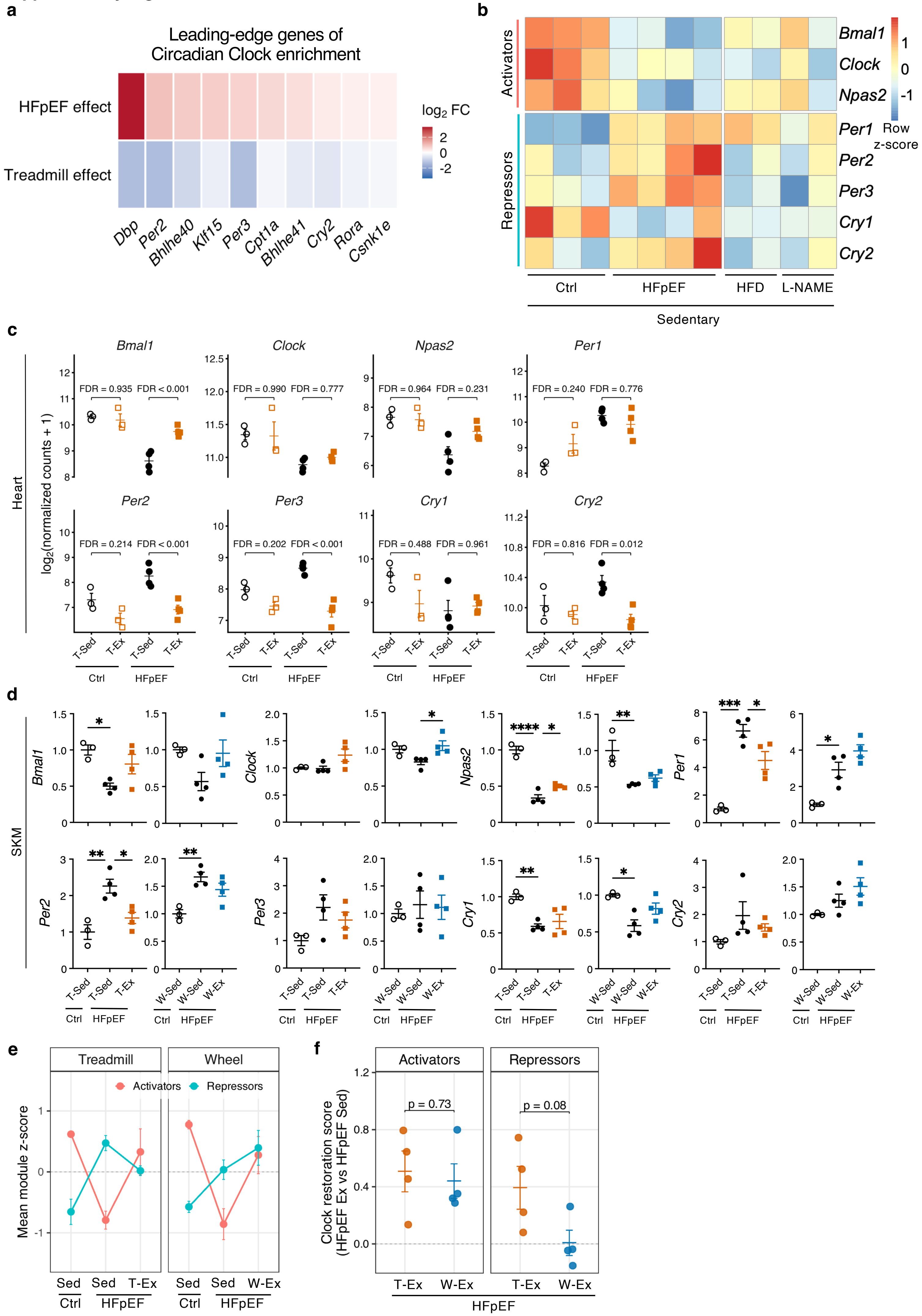

**Supplementary Fig. 3 Clock-gene signatures in heart and skeletal muscle across HFpEF and exercise modalities.**

**a**, Log2 fold changes of leading-edge genes contributing to the opposing Reactome Circadian Clock enrichment in the HFpEF-effect and treadmill-effect comparisons ($n = 4$ per group). **b**, Row-scaled z-score heatmap of core cardiac clock-gene expression in the treadmill cohort, including sedentary control, combined HFD/L-NAME HFpEF, HFD-only and L-NAME-only mice ($n = 2–4$ per group). **c**, Normalised RNA-seq counts of core clock genes in sedentary and treadmill-exercised control and HFpEF hearts ($n = 3–4$ per group). Values are shown as $\log_2(\text{normalised counts} + 1)$. FDR-adjusted P values were obtained from DESeq2 analyses. **d**, Skeletal muscle (SKM) RT-qPCR expression of clock activator and Period/Cryptochrome negative-feedback genes across treadmill and wheel-running cohorts ($n = 3–4$ per group). **e**, SKM activator and repressor module z-scores derived from the RT-qPCR panel ($n = 3–4$ per group). **f**, Directional clock-module restoration scores comparing treadmill and wheel exercise in HFpEF SKM; scores were calculated independently within each cohort relative to its own HFpEF sedentary group, and higher values indicate greater reversal of the HFpEF-associated expression change ($n = 4$ per group). Data are mean ± s.e.m. Statistical comparisons in **d** used one-way ANOVA with Tukey’s multiple-comparisons test; comparisons in **f** used two-tailed unpaired Student’s t-tests. *$P < 0.05$, **$P < 0.01$, ***$P < 0.001$, ****$P < 0.0001$.

### Supplementary Figure 4

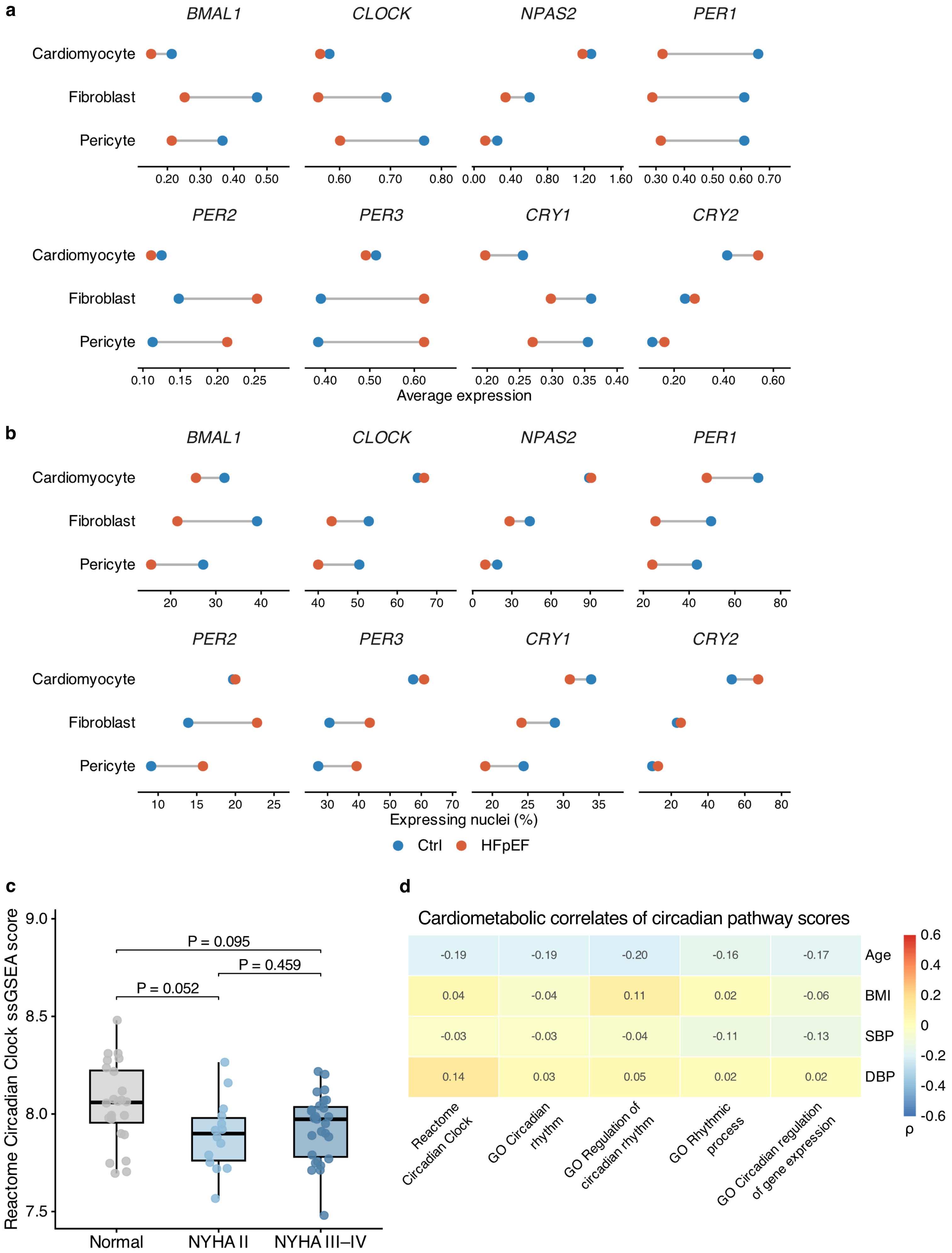

**Supplementary Fig. 4 Cell-type-specific core clock-gene expression and clinical correlates of circadian pathways in human HFpEF.**

**a,b,** Average expression (**a**) and percentage of nuclei with detectable expression (**b**) of core clock genes in cardiomyocytes, fibroblasts and pericytes from published human HFpEF single-nucleus RNA-seq analyses (SCP3342)[17] (Ctrl, $n = 24$; HFpEF, $n = 19$). **c**, Reactome Circadian Clock ssGSEA scores derived from published human cardiac bulk RNA-seq data (Zenodo: 10.5281/zenodo.4287234)[16] in non-failing controls ($n = 24$) and patients with HFpEF ($n = 41$) stratified by New York Heart Association (NYHA) class II or class III–IV. Statistical comparisons were performed using the Kruskal–Wallis test followed by Dunn’s multiple-comparisons test with Holm correction. **d**, Spearman correlation coefficients ($\rho$) between ssGSEA scores for five circadian gene sets and age, body mass index (BMI), systolic blood pressure (SBP) and diastolic blood pressure (DBP) in HFpEF ($n = 41$).
